# First case of chicken chapparvovirus 1-associated hepatitis in a broiler chicken

**DOI:** 10.64898/2026.12.10.773105

**Authors:** Soma Ito, Kaede Ono, Masumi Sato, Nobuyuki Tsutsumi, Katsuaki Sugiura

**Affiliations:** Nippon Institute for Biological Science, 9-2221-1 Shin-machi, Ome, Tokyo 198-0024, Japan; Nisseiken Co., Ltd., 9-2221-1 Shin-machi, Ome, Tokyo 198-0024, Japan

**Author notes:** Corresponding author: Soma Ito Nippon Institute for Biological Science, 9-2221-1 Shin-machi, Ome, Tokyo 198-0024, Japan.

**Keywords:** chicken, chicken chapparvovirus 1, infectious bursal disease virus, intranuclear inclusion body, liver, pathology

## Abstract

A 35-day-old broiler chicken presenting with hepatic discoloration and hemorrhage was examined. Histopathology revealed necrotizing hepatitis characterized by hepatocellular architectural disruption, steatosis, and intranuclear inclusion bodies. Virological testing of the liver excluded fowl adenovirus and identified chicken chapparvovirus 1 (ChChPV1). *In situ* hybridization localized ChChPV1 DNA to hepatocytes, as well as intravascular macrophage-like cells across multiple organs. No distinct viral particles were observed by transmission electron microscopy. Furthermore, coinfection with infectious bursal disease virus (genogroup A2d) was confirmed and presumably caused splenic and bursal lymphoid depletion, which may have contributed to the development of ChChPV1-associated hepatitis. These findings suggest that ChChPV1 primarily targets hepatocytes and exhibits pathological features similar to those of chicken chapparvovirus 2. This study provides the first evidence of the pathogenic potential of ChChPV1 in chicken liver and underscores the importance of considering this emerging pathogen in the differential diagnosis of inclusion body hepatitis.

---

Members of the family *Parvoviridae* are small, non-enveloped viruses (23–28 nm in diameter) with linear single-stranded DNA genomes.^1^ The term “chapparvovirus” was initially used as a provisional designation for a divergent clade of vertebrate parvoviruses identified via fecal metagenomics.^2,3^ This name derives from the acronym CHAP, denoting the chiropteran, avian, and porcine hosts of initial detection. Because these viruses were more closely related to invertebrate-infecting members of the subfamily *Densovirinae* than to members of the subfamily *Parvovirinae*, most formerly unclassified chapparvoviruses were assigned to the genus *Chaphamaparvovirus* within the newly established subfamily *Hamaparvovirinae* in 2020.^2^ Following subsequent taxonomic revision, *Chaphamaparvovirus* was renamed *Chaphamavirus* and is now classified within the subfamily *Hamavirinae* of the family *Parvoviridae*.

Two chicken chaphamaviruses, both discovered via metagenomics, are currently recognized: *Chaphamavirus galliform3* (chicken chapparvovirus 1; ChChPV1), to our knowledge first detected in the intestinal contents of broiler chickens with runting-stunting syndrome in South Korea and deposited in GenBank in 2014,^4^ and *Chaphamavirus galliform2* (chicken chapparvovirus 2; ChChPV2), identified alongside ChChPV1 from broiler feces in Brazil in 2019.^5^ While a Chinese epidemiological investigation found an association between ChChPV2 detection and diarrhea,^6^ both viruses have been detected in clinically healthy chickens, suggesting that they may be part of the normal intestinal microbiota.^5,7^

In 2024, Fujino et al. reported ChChPV2 infection in debilitated broilers in Japan.^8^ Postmortem examination revealed severe hepatitis characterized by multifocal hemorrhage, lymphocytic infiltration, hepatocellular apoptosis, and intranuclear inclusion bodies within hepatocytes, which were positive for ChChPV2 by *in situ* hybridization (ISH). Although one chicken was coinfected with chicken anemia virus, these findings provided the first evidence implicating ChChPV2 as a potential cause of hemorrhagic hepatitis.^8^ To date, the pathogenicity of ChChPV1 remains poorly understood, and its pathological features in chickens are undocumented. Here, we report a case of ChChPV1 infection in Japan and characterize the associated hepatic lesions.

On a farm in the Tohoku region of Japan housing approximately 156,570 Ross 308 broilers, mortality increased at 28–35 days of age, reaching approximately 0.5% per day in each house. Feed and water intake declined, and surviving birds developed whitish diarrhea. The flock had been vaccinated against Marek’s disease, fowlpox, infectious bursal disease (IBD), infectious bronchitis, and Newcastle disease. Necropsy by the farm veterinarian revealed mild icterus, hepatic discoloration with brown macular foci (Fig. 1a), renal enlargement without urate deposition, and pulmonary and tracheal congestion. Tissue samples of the liver, kidneys, spleen, heart, bursa of Fabricius (BF), thymus, and cecum were collected from a dead 35-day-old chicken, initially fixed in ALTFiX (Falma Co., Ltd., Tokyo, Japan), and submitted for pathological examination. Upon receipt, the samples were post-fixed in 10% neutral-buffered formalin. Additionally, unfixed liver and BF samples were refrigerated for virological testing. Fixed tissues were routinely processed, paraffin-embedded, sectioned at 4 μm, and stained with hematoxylin and eosin.

**Figure 1.**
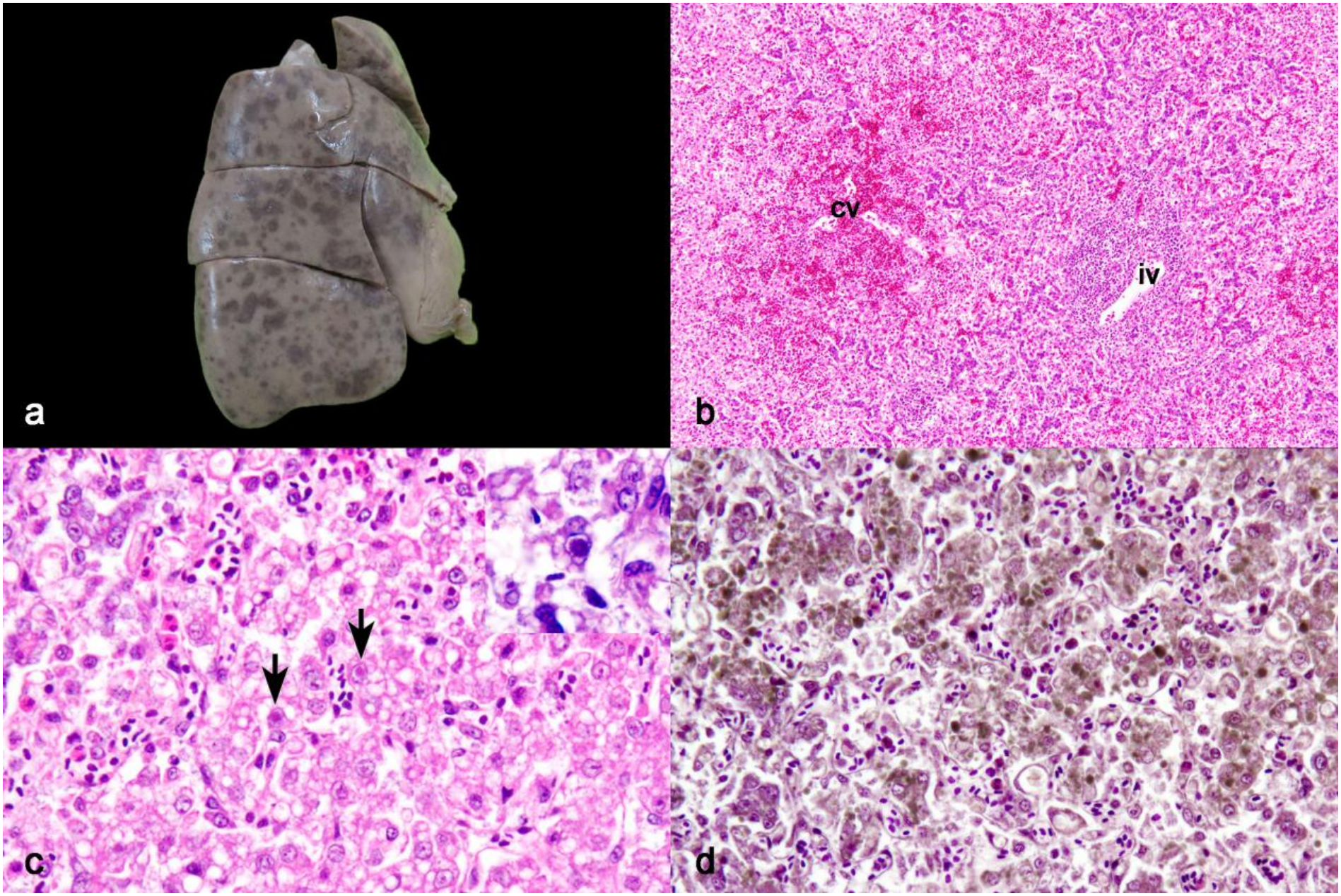
Chicken chapparvovirus 1 infection, liver, chicken. **a)** Discoloration and brown macular foci observed after fixation. **b)** Centrilobular hemorrhage and inflammatory cell infiltration in the portal areas. cv, central vein; iv, interlobular vein. Hematoxylin and eosin (HE). **c)** Hepatocytes exhibiting necrosis with cytoplasmic vacuolation and Cowdry type A intranuclear inclusion bodies that are either eosinophilic (arrows) or basophilic (inset). HE. **d)** Black deposits within hepatocytes, indicative of lipid accumulation. HE section prepared using the *en bloc* osmium tetroxide technique.

Histologically, hepatocytes exhibited diffuse necrosis with cytoplasmic vacuolation, and portal areas were extensively infiltrated by degenerate heterophils and mononuclear cells (Fig. 1b, c). Some vacuoles contained cellular debris.

Hepatocytes occasionally contained eosinophilic or basophilic intranuclear inclusion bodies, predominantly Cowdry type A and rarely full type. Hepatic cord disorganization obscured the sinusoids and was accompanied by mild heterophilic infiltration and multifocal centrilobular hemorrhages with brown deposits. Bile ductular hyperplasia was evident, mainly in periportal areas. Additionally, marked lymphocyte depletion occurred in the splenic periellipsoidal lymphatic sheaths and bursal lymphoid follicles (Supplemental Fig. S1). No significant changes were observed in the thymus, making chicken anemia virus involvement unlikely.

Hepatocellular changes were further evaluated using the *en bloc* osmium tetroxide technique for lipid detection,^9^ terminal deoxynucleotidyl transferase-mediated dUTP nick-end labeling (TUNEL) assay, and immunohistochemistry (IHC) for cleaved caspase-3 as an apoptosis marker (Supplemental Material). The osmium tetroxide technique revealed black lipid deposits within hepatocellular cytoplasmic vacuoles (Fig. 1d). TUNEL-positive signals were detected in affected hepatocyte nuclei, intravacuolar cellular debris, and degenerate inflammatory cells with pyknotic nuclei (Fig. 2a). Conversely, cleaved caspase-3 immunolabeling was observed in degenerate inflammatory cells but was faint and restricted to rare hepatocytes (Fig. 2a, inset).

**Figure 2.**
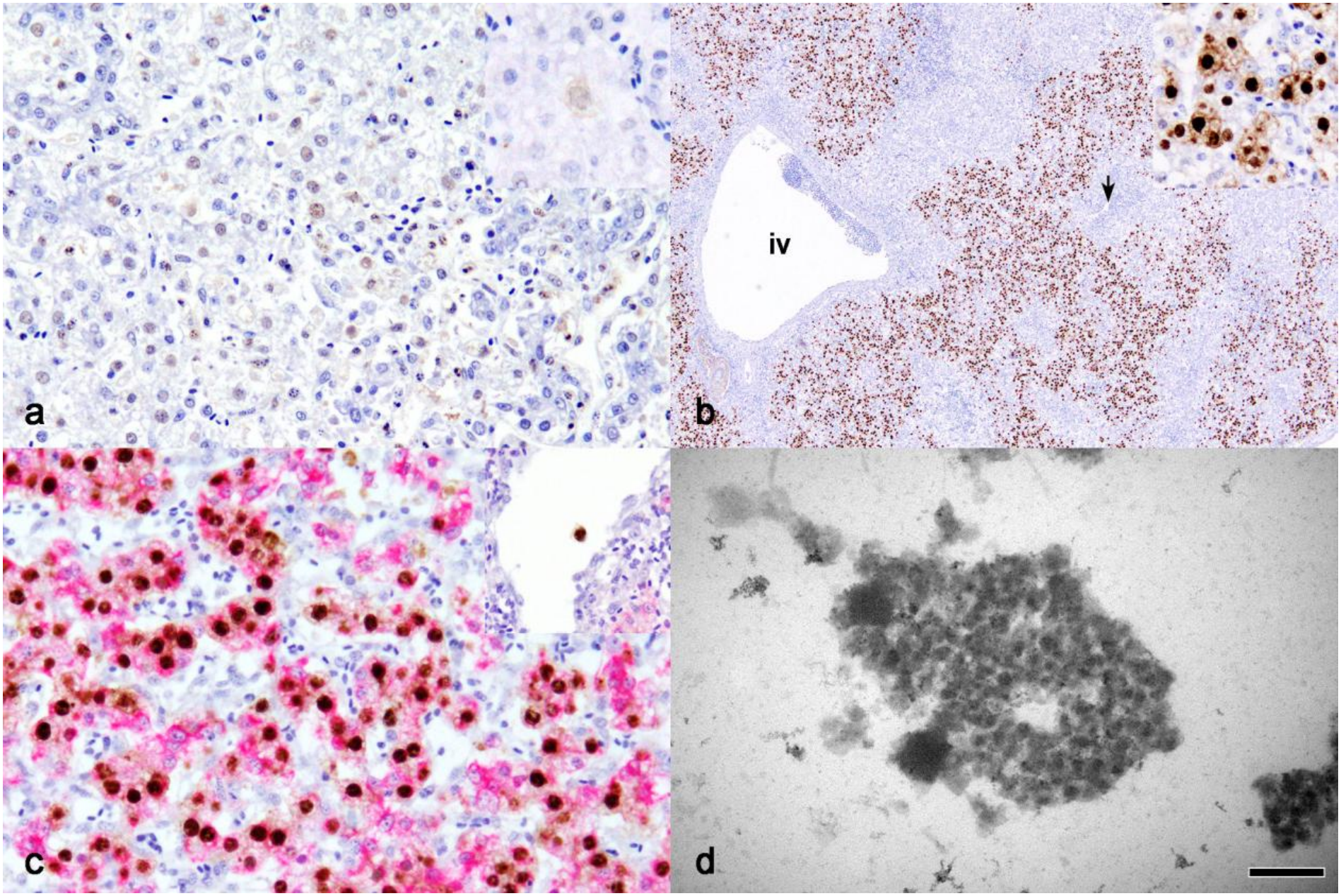
Chicken chapparvovirus 1 (ChChPV1) infection, liver, chicken. **a)** Diffuse nuclear signals and rare cytoplasmic immunolabeling for cleaved caspase-3 (inset) in hepatocytes. Terminal deoxynucleotidyl transferase-mediated dUTP nick-end labeling assay. **b)** Numerous hepatocytes showing strong nuclear signals and fine cytoplasmic signals (inset, higher magnification). Arrow, central vein; iv, interlobular vein. *In situ* hybridization (ISH) targeting ChChPV1 *VP1*. **c)** ISH signals in hepatocytes immunolabeled for pan-cytokeratin and in an intravascular blood cell that is not immunolabeled for pan-cytokeratin (inset). Dual ISH and immunohistochemistry. **d)** Intranuclear aggregation of coarse granular structures individually measuring approximately 30–40 nm in diameter. Transmission electron microscopy of a hepatocyte intranuclear inclusion body prepared from a hematoxylin and eosin-stained section. Bar = 200 nm.

Polymerase chain reaction (PCR) assays were performed to screen for ChChPV, IBD virus (IBDV), and fowl adenovirus (Supplemental Material) using previously published primers (Table 1).^6,10,11^ PCR yielded a ChChPV-specific amplicon from the liver and an IBDV-specific amplicon from the BF, which were sequenced using the corresponding amplification primers by FASMAC Co., Ltd. (Kanagawa, Japan) and analyzed using BLAST.^12^ The determined 303-bp ChChPV sequence shared 99.7% nucleotide identity with a Swiss ChChPV1 *VP1* sequence (GenBank accession number: OM469038) and 72.9% identity with a Japanese ChChPV2 *VP1* sequence (GenBank accession number: LC790296.2). The determined 474-bp IBDV sequence shared 97.6% nucleotide identity with an IBDV *VP2* sequence (GenBank accession number: MH879122) and contained genogroup A2d-specific amino acid substitutions, including 241K in P_BC_ and 252I in P_DE_.^10^

**Table 1.**
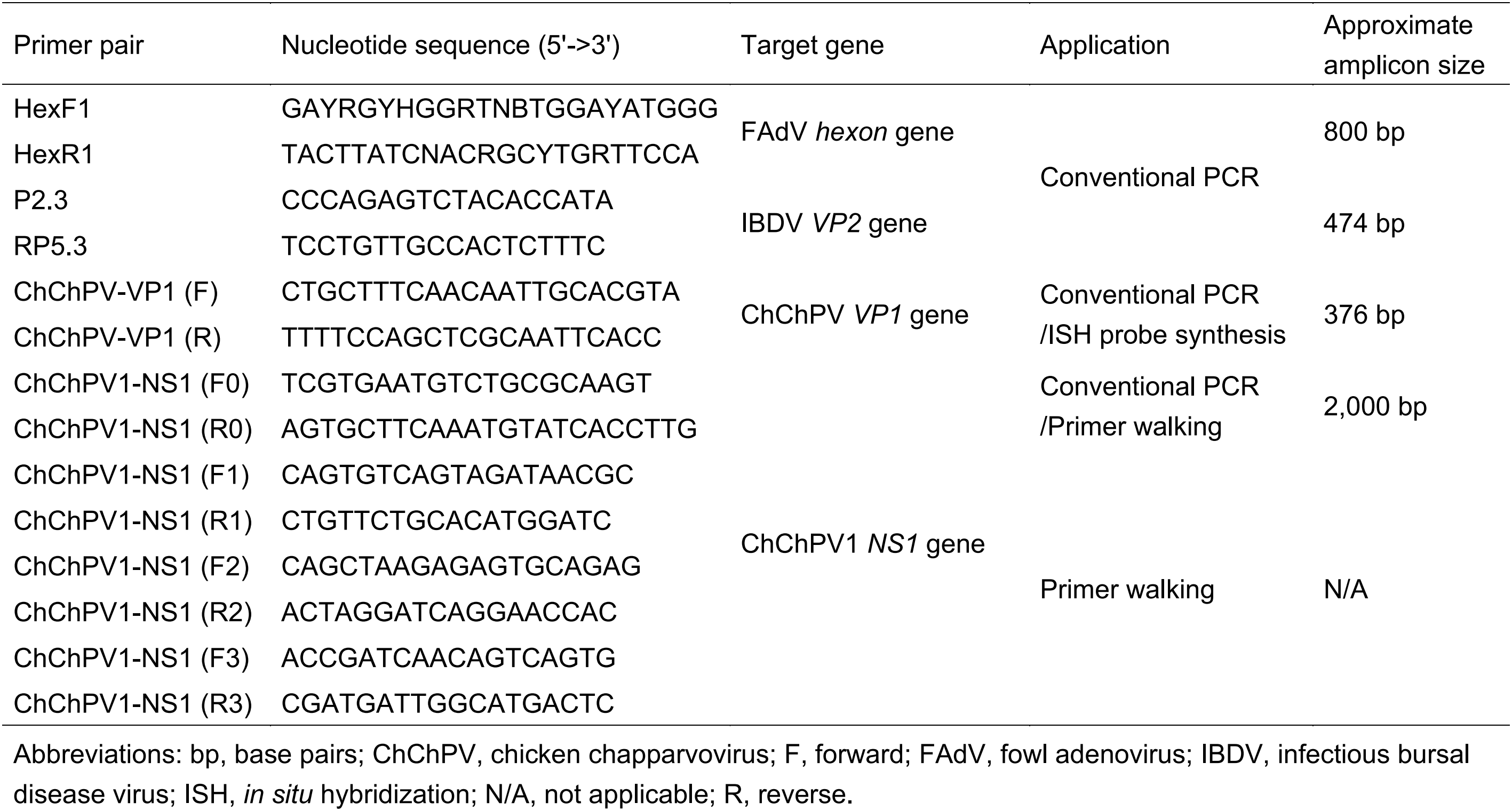
Information of primers used in this study.

In principle, parvoviruses are classified within the same species when their NS1 proteins exhibit more than 85% amino acid sequence identity.^2^ To confirm the ChChPV species identity, the complete 2,022-bp *NS1* nucleotide sequence was determined by primer walking (Supplemental Material). The encoded 673-amino-acid protein shared 98.7% sequence identity with a reference ChChPV1 NS1 protein (GenBank accession number: UNY48145).^7^

DNA ISH targeting the ChChPV1 *VP1* (Supplemental Material) revealed strong nuclear and fine cytoplasmic signals in numerous hepatocytes (Fig. 2b), predominantly within the intermediate zone of hepatic lobules. Dual ISH-IHC using an anti-pan-cytokeratin antibody (Supplemental Material) confirmed that nearly all ISH-positive cells were immunolabeled for pan-cytokeratin, supporting the identification of hepatocytes as the primary target of ChChPV1 infection (Fig. 2c). ISH signals were also detected in pan-cytokeratin-negative blood cells, presumably macrophages, within interlobular veins (Fig. 2c) and the vasculature of the kidneys, spleen, heart, BF, thymus, and cecum, whereas the parenchyma of these organs was negative.

Transmission electron microscopy of fixed liver tissues (Supplemental Material) showed homogeneously electron-dense lipid droplets within the hepatocyte cytoplasm (Supplemental Fig. S2). Moreover, hematoxylin and eosin-stained sections were embedded *in situ* using inverted gelatin capsules targeting basophilic intranuclear inclusion bodies (Supplemental Material). Ultrastructurally, no distinct viral particles arranged in crystalline arrays were observed; instead, coarse granular structures (approximately 30–40 nm in diameter) with ambiguous borders rarely aggregated within nuclei (Fig. 2d).

This study documents ChChPV1 infection in a broiler with necrotizing hepatitis characterized by diffuse hepatocellular steatosis and intranuclear inclusion bodies.

Viral DNA localization within affected hepatocytes indicates that ChChPV1 contributed substantially to the hepatic lesions. The gross and histological features resembled those in ChChPV2-infected broilers and Phasianus chapparvovirus 1-infected pheasants,^8,13^ suggesting that ChChPV1 exhibits hepatotropism and may cause hepatitis similar to these viral infections. While a previous study inferred apoptosis of ChChPV2-infected hepatocytes from cellular morphology,^8^ apoptosis remained unconfirmed here because cleaved caspase-3 immunolabeling was faint despite TUNEL positivity. The TUNEL assay is non-specific for apoptosis; only signals consistent with apoptotic bodies are strictly indicative, whereas nuclear-sized round signals, as observed here, can occur in various forms of cell death.^14^ Thus, hepatocellular death was provisionally interpreted as necrosis in this case. However, typical coagulative necrosis was absent; rather, disruption of the cellular architecture likely resulting from steatosis, although requiring differentiation from postmortem changes, was characteristic.

No definitive viral particles were identified by electron microscopy.

Occasionally observed intranuclear granular aggregates were larger than typical parvoviruses, and their biological significance remained unclear. The comparable size of parvoviruses to intranuclear heterochromatin strands makes distinguishing viral particles difficult, thereby limiting the sensitivity of transmission electron microscopy.^15^ Alternatively, despite the presence of the viral genome, infection may not have progressed to virion assembly. Pending confirmation of productive infection, abundant intranuclear ChChPV1 DNA detected by ISH is consistent with the possibility of viral genome replication in hepatocytes. Because parvoviruses cannot induce quiescent cells into S phase, which is required to generate viral transcription templates, their productive replication is generally limited to actively dividing cells.^16^ Given minimal hepatocyte proliferation under normal conditions,^17^ ChChPV1 may represent an atypical parvoviral cellular tropism. Another possibility is that active somatic growth in a juvenile chicken or compensatory hepatocyte regeneration following hepatic injury could provide dividing cells for viral replication.

While prior detection of ChChPV1 in intestinal contents suggests fecal-oral transmission,^4,5^ ISH did not reveal viral localization in the cecum. Further investigation of other intestinal regions is warranted to clarify viral entry and shedding. Interestingly, ISH detected ChChPV1 DNA in macrophage-like blood cells, suggesting macrophage-mediated portal dissemination from the intestine to the liver. However, it should be noted that ISH cannot distinguish active infection from phagocytosis.

*NS1* gene sequencing enabled the definitive identification of ChChPV1, whereas initial detection was achieved using a primer pair targeting the *VP1* region, previously described as ChChPV2-specific.^8^ Although broader sequencing is required, this ChChPV1 strain likely harbors high nucleotide sequence similarity to ChChPV2 within the primer-binding sites, accounting for the cross-reactivity. PCR using these primers alone may be insufficient to distinguish the two viruses, highlighting the diagnostic importance of sequence-based phylogenetic analysis.

Conversely, the ISH probe was designed from the ChChPV1 *VP1* sequence determined in this study, which shares low identity (72.9%) with that of the reference ChChPV2; thus, cross-hybridization between the two viruses is considered unlikely.

Inclusion body hepatitis caused by fowl adenovirus was an important differential diagnosis and was excluded by PCR assay. Comparable lesions in this ChChPV1-infected case underscore the necessity of molecular diagnostics to differentiate these diseases. The detected IBDV was classified into genogroup A2d, known as the novel antigenic variant, which emerged in China in the mid-2010s and causes prolonged B-cell depletion in the BF and spleen.^10,18,19^ Since no vaccines containing genogroup A2 IBDV strains are currently used in Japan,^10^ field IBDV infection presumably contributed to the lymphoid lesions in this case. A previous study of ChChPV2 infection suggested that immunosuppression associated with chicken anemia virus coinfection potentially enhanced ChChPV2 pathogenicity.^8^ Similarly, IBDV-induced immunosuppression may have predisposed this chicken to ChChPV1-associated hepatitis.

In conclusion, this study characterizes the pathology of ChChPV1 infection in a chicken and provides the first evidence of its potential role in hepatitis. Despite severe hepatic lesions, their clinical significance remains uncertain, and this study is limited to a single case of natural infection. Nevertheless, considering its potential to induce hepatic lesions resembling inclusion body hepatitis, the epidemiological trends of this emerging virus should be closely monitored.

## Acknowledgments

The authors are grateful to Ms. Hanako Okamoto for providing the samples, Dr. Makoto Haritani for his valuable advice on the *in situ* embedding technique for hematoxylin and eosin-stained sections using inverted gelatin capsules, Mr.

Fumitoshi Umeda for his technical expertise in preparing the pathological specimens, and Ms. Shiori Oguro for her assistance with virological testing.

## Authors’ Contributions

SI performed the pathological examinations and identified ChChPV1; KO performed the testing for fowl adenovirus and IBDV; MS assisted with sample preparation and observation for transmission electron microscopy; NT designed and advised on the genetic analysis of ChChPV1 using primer walking; NT and KS supervised the study; and the manuscript was written by SI with contributions from the other authors.

