## Supplemental Material for "First case of chicken chapparvovirus 1-associated hepatitis in a broiler chicken"

**Supplemental Methods**

*Immunohistochemistry (IHC) for cleaved caspase-3*

Deparaffinized tissue sections of the liver were treated with 10% hydrogen peroxide (H₂O₂) in methanol at room temperature for 5 minutes to block endogenous peroxidase activity. Antigen retrieval was performed by autoclaving the sections at 121°C for 10 minutes in Target Retrieval Solution (pH 9.0; Agilent Technologies/Dako, Glostrup, Denmark). To reduce nonspecific binding, the sections were incubated in 8% skim milk in Tris-buffered saline (TBS) at 37°C for 40 minutes. The sections were then incubated with anti-cleaved caspase-3 (Asp175) antibody (#9661; diluted 1:400; Cell Signaling Technology, Danvers, MA, USA) at 4°C overnight. A horseradish peroxidase-conjugated anti-rabbit IgG polymer (Agilent Technologies/Dako) was applied at 37°C for 60 minutes, followed by rinsing with TBS. Immunoreactivity was visualized using 0.05% 3,3′-diaminobenzidine (DAB; Dojindo Laboratories, Kumamoto, Japan) in Tris-hydrochloric acid buffer containing 0.03% H₂O₂, and the sections were counterstained with hematoxylin. Normal intestinal tissue from a healthy chicken served as the positive control.

*Terminal Deoxynucleotidyl Transferase-mediated dUTP Nick-end Labeling Assay*

The assay was performed using the Apoptosis *in situ* Detection Kit (Fujifilm Wako Pure Chemical Corporation, Osaka, Japan) according to the manufacturer’s instructions. Deparaffinized tissue sections of the liver were treated with protease solution at 37°C for 5 minutes. After washing with phosphate-buffered saline (PBS), the sections were incubated with terminal deoxynucleotidyl transferase solution at 37°C for 10 minutes. Following another PBS wash, endogenous peroxidase activity was blocked with 10% H₂O₂ in methanol at room temperature for 5 minutes. The sections were subsequently washed and incubated with a horseradish peroxidase-conjugated antibody at 37°C for 10 minutes. Immunoreactivity was visualized using 0.05% DAB in Tris-hydrochloric acid buffer containing 0.03% H₂O₂, and the sections were counterstained with hematoxylin. The bursa of Fabricius (BF) from a chicken with infectious bursal disease served as the positive control.

*Nucleic Acid Extraction and Polymerase Chain Reaction (PCR)*

Total DNA was extracted by adding 2 µL of proteinase K to 50 µL of a 10% liver tissue homogenate prepared in PBS, followed by incubation at 37°C for 90 minutes and heat treatment at 95°C for 5 minutes. Total RNA was extracted from a 10% BF tissue homogenate prepared in PBS using the QIAamp Viral RNA Mini Kit (QIAGEN, Hilden, Germany).

Fowl adenovirus-specific PCR was performed using the following reaction mixture: 5.0 μL EmeraldAmp PCR Master Mix (Takara Bio Inc., Shiga, Japan), 0.5 μL HexF1 primer (10 μM), 0.5 μL HexR1 primer (10 μM), and 1.0 μL of template DNA extracted from the liver sample. Distilled water (DW) was added to a final volume of 10 μL. The thermal cycling conditions were as follows: pre-denaturation at 94°C for 2 minutes, followed by 35 cycles of denaturation at 94°C for 40 seconds, annealing at 55°C for 40 seconds, and extension at 72°C for 1 minute.

Chicken chapparvovirus (ChChPV)-specific PCR was performed using the following reaction mixture: 12.5 μL KOD One PCR Master Mix (TOYOBO Co., Ltd., Osaka, Japan), 0.75 μL ChChPV-VP1 (F) primer (10 μM), 0.75 μL ChChPV-VP1 (R) primer (10 μM), and 1.0 μL of template DNA extracted from the liver sample. DW was added to a final volume of 25 μL. The thermal cycling conditions were as follows: pre-denaturation at 94°C for 2 minutes, followed by 45 cycles of denaturation at 98°C for 10 seconds, annealing at 59.8°C for 5 seconds, and extension at 68°C for 1 second.

Infectious bursal disease virus-specific reverse transcription PCR was performed using the PrimeScript One Step RT-PCR Kit Ver.2 (Takara Bio Inc.). A mixture containing 2 µL of template RNA extracted from the BF sample, 1.0 µL of RP5.3 primer (10 µM), and 6.0 µL of DW was heated at 96°C for 2 minutes and then chilled on ice for 3 minutes. Subsequently, 1 µL of PrimeScript 1 Step Enzyme Mix, 12.5 µL of 2× 1 Step Buffer, and 1 µL of P2.3 primer (10 µM) were added. DW was then added to a final volume of 25 μL. The thermal cycling conditions were as follows: reverse transcription at 50°C for 30 minutes and pre-denaturation at 94°C for 2 minutes, followed by 35 cycles of denaturation at 94°C for 15 seconds, annealing at 52°C for 30 seconds, and extension at 72°C for 45 seconds.

PCR amplicons were separated by electrophoresis on 2% agarose gels. Each PCR assay included a negative control in which DW was used in place of the template. Previously confirmed positive samples were also included as positive controls in all assays except the ChChPV-specific PCR.

*Determination of the Complete ChChPV1 NS1 Sequence by Primer Walking*

Eight primers, ChChPV1-NS1 (F0–F3) and ChChPV1-NS1 (R0–R3), were newly designed for primer walking (Table 1). Primer design was based on conserved regions identified through multiple sequence alignment of the NS1 gene sequences of previously reported ChChPV1 strains available in the DNA database (GenBank accession numbers: MW306779, OM469038, and NC_075989).

Initially, the entire ChChPV1 NS1 gene region (approximately 2,000 bp) was amplified by conventional PCR using the following reaction mixture: 12.5 μL KOD One PCR Master Mix (TOYOBO Co., Ltd.), 0.75 μL ChChPV1-NS1 (F0) primer (10 μM), 0.75 μL ChChPV1-NS1 (R0) primer (10 μM), and 1.0 μL of template DNA extracted from the liver sample. DW was added to a final volume of 25 μL. The thermal cycling conditions were as follows: pre-denaturation at 94°C for 2 minutes, followed by 45 cycles of denaturation at 98°C for 10 seconds, annealing at 57°C for 5 seconds, and extension at 68°C for 5 seconds. The PCR amplicon was separated by electrophoresis on 2% agarose gels and purified using the Wizard SV Gel and PCR Clean-Up System (Promega, Madison, WI, USA).

For Sanger sequencing, aliquots of the purified amplicon were mixed separately with each of the eight primers, and the resulting reactions were submitted to FASMAC Co., Ltd. (Kanagawa, Japan). The sequences obtained from both directions were assembled and aligned to determine the complete nucleotide sequence of the ChChPV1 *NS1* gene.

*In Situ Hybridization (ISH)*

Using DNA extracted from the liver sample as a template, a digoxigenin (DIG)-labeled DNA probe for the ChChPV1 *VP1* gene was obtained by PCR using the amplification primers (Table 1) and the PCR DIG Probe Synthesis Kit (Roche Diagnostics, Mannheim, Germany). After amplification, the amplicon was confirmed by gel electrophoresis as described above.

Chromogenic ISH was performed on sections of the liver, kidneys, spleen, heart, BF, thymus, and cecum. Deparaffinized tissue sections were treated with 10% H_2_O_2_ in methanol at room temperature for 5 minutes to block endogenous peroxidase activity, followed by enzymatic digestion with the Carezyme III: Pronase Kit (Biocare Medical, Pacheco, CA, USA) at room temperature for 10 minutes. The sections were then pretreated by autoclaving at 105°C for 15 minutes in 10 mM citrate buffer (pH 6.0). The DIG-labeled probe was diluted in hybridization solution (Sigma-Aldrich, St. Louis, MO, USA) to a final concentration of approximately 1 ng/µL and heated at 98°C for 10 minutes to denature the probe DNA. The probe was applied to the tissue sections, which were then covered with coverslips and heated on a hot plate at 98°C for 5 minutes to denature the tissue DNA. Hybridization was subsequently performed in an incubator at 40°C for 16 hours. After washing with 2× saline-sodium citrate (SSC) buffer, 0.1× SSC buffer, and TBS, the sections were incubated in 1.5% Blocking Reagent (Roche Diagnostics) in TBS at room temperature for 30 minutes. They were then incubated with a mouse anti-DIG antibody (catalog number: B7405, clone DI-22; diluted 1:200; Sigma-Aldrich) at 37°C for 1 hour. A horseradish peroxidase-conjugated anti-mouse IgG polymer (Agilent Technologies/Dako) was applied at 37°C for 40 minutes, followed by rinsing with TBS. Immunoreactivity was visualized using 0.05% DAB in Tris-hydrochloric acid buffer containing 0.03% H₂O₂, and the sections were counterstained with hematoxylin. Negative controls included liver sections from the present case treated with hybridization solution lacking the probe and liver sections from a healthy chicken of a similar age without lesions.

*Dual ISH-IHC*

After DAB coloring in the ISH described above, the bound antibodies were eluted by autoclaving the sections at 121°C for 1 minute in 10 mM citrate buffer (pH 6.0). For the subsequent IHC procedure, the sections were incubated with an anti-pan-cytokeratin antibody (clone AE1/AE3; ready-to-use; Novus Biologicals, Centennial, CO, USA) at 37°C for 1 hour. An alkaline phosphatase-conjugated anti-mouse antibody (Histofine Simple Stain AP (M); Nichirei Biosciences Inc., Tokyo, Japan) was then applied at 37°C for 40 minutes. Immunoreactivity was visualized using Fast Red II (Nichirei Biosciences Inc.), followed by counterstaining with hematoxylin.

*Transmission Electron Microscopy*

Fixed liver tissue was cut into approximately 1-mm³ pieces and washed with PBS. The tissue samples were pre-fixed with 2.5% glutaraldehyde for 2 hours at 4°C, followed by post-fixation with 1% osmium tetroxide for 2 hours at 4°C. After washing with DW, the samples were dehydrated through a graded ethanol series (50%–100%) and treated with QY-1 (Nisshin EM Co., Ltd., Tokyo, Japan). The samples were then embedded in resin, prepared using the Quetol-651 kit (Nisshin EM Co., Ltd.), and polymerized overnight at 60°C. As a comparative control, normal liver tissue collected from a 4.5-week-old layer chicken was also processed using the same procedure.

Resin-embedded specimens were also prepared using the inverted capsule embedding method to examine hepatocytic intranuclear inclusions observed in hematoxylin and eosin-stained sections. After removing the coverslips by immersion in xylene, the sections were rehydrated through a graded ethanol series (100%–70%). Following a DW wash, the sections were post-fixed with 1% osmium tetroxide for 1 hour at room temperature and then dehydrated through a graded ethanol series (50%–100%). A gelatin capsule filled with resin was inverted over the region of interest on each section, and the resin was polymerized for 48 hours at 60°C. The gelatin capsules were detached from the glass slides on a hot plate heated at 115°C, thereby transferring the target tissue sections onto the tips of the capsules.

The embedded tissues were sectioned at a thickness of 80 nm using a Leica EM UC7 ultramicrotome (Leica Microsystems GmbH, Wetzlar, Germany). The ultrathin sections were stained with EM Stainer (Nisshin EM Co., Ltd.) and lead citrate and examined using a JEM-1400 transmission electron microscope (JEOL Ltd., Tokyo, Japan).
