## Supplemental Fig. S1 for "First case of chicken chapparvovirus 1-associated hepatitis in a broiler chicken"

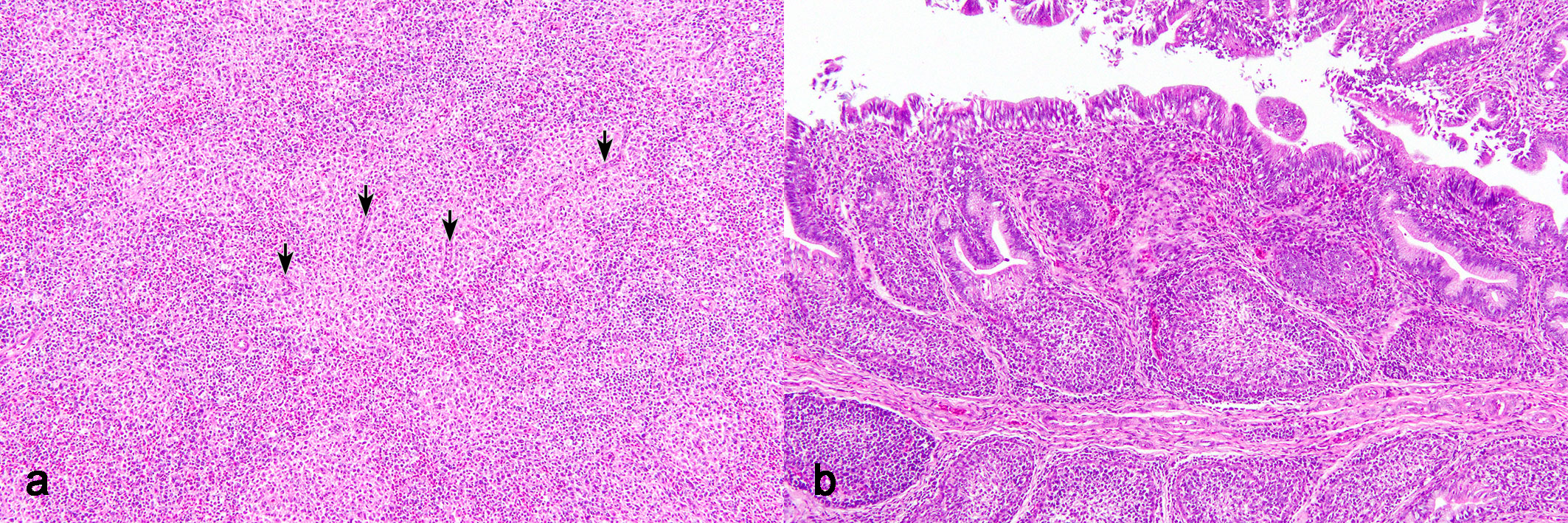

**Supplemental Figure S1.** Histological changes associated with infectious bursal disease virus infection in a chicken infected with chicken chapparvovirus 1. Hematoxylin and eosin. **a)** Spleen. Lymphocyte depletion in the periellipsoidal lymphatic sheaths surrounding penicilliform capillaries (arrows). **b)** Bursa of Fabricius. Follicular lymphocyte depletion, destruction of lymphoid follicles with epithelial infoldings into the parenchyma, and stromal fibrosis.
