## Supplemental Fig. S2 for "First case of chicken chapparvovirus 1-associated hepatitis in a broiler chicken"

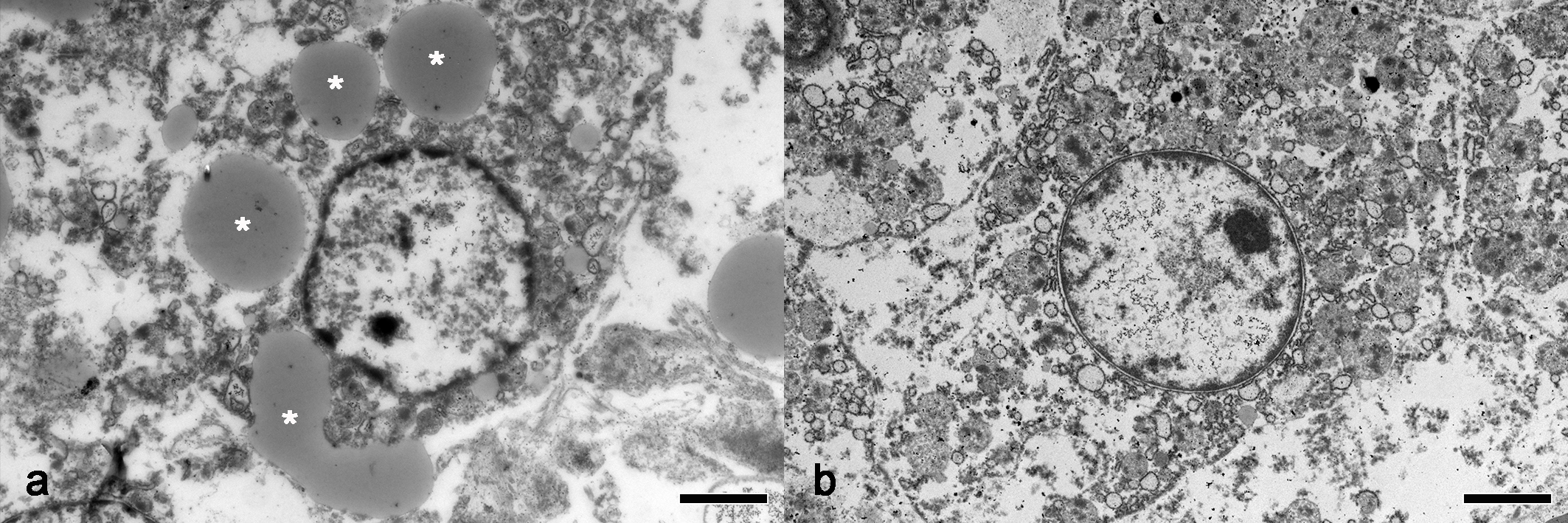

**Supplemental Figure S2.** Transmission electron microscopy of fixed liver tissue. Bar = 2 μm. **a)** Affected hepatocytes of a chicken infected with chicken chapparvovirus 1. Lipid droplets exhibiting homogeneous electron density occupy the cytoplasm (asterisks). **b)** Normal hepatocytes of a layer chicken serving as a comparative control. No noticeable changes are observed.
